# Microglial corticotropin-releasing hormone receptor 1 signaling shapes developmental and behavioral outcomes following early-life adversity

**DOI:** 10.64898/2026.12.11.773447

**Authors:** J.H. Shehu, F.H. Mroue-Ruiz, S. Heist, J.L. Bolton

## Abstract

Early-life adversity (ELA) is a significant risk factor for the development of depression and other psychiatric disorders, in part through its lasting effects on stress-response systems such as the hypothalamic-pituitary-adrenal axis. Previous work has shown that ELA disrupts microglial engulfment specifically of excitatory synapses onto corticotropin-releasing hormone (CRH)-expressing neurons in the hypothalamic paraventricular nucleus (PVN), leading to aberrant stress- and threat-response behavior in adulthood. However, the contribution of microglial stress hormone receptors remains unclear. Here, we investigated whether microglial corticotropin-releasing hormone receptor 1 (mCRHR1) signaling contributes to ELA-induced changes in PVN microglial function, excitatory synapse development, and subsequent behavioral outcomes, using a limited bedding and nesting model for ELA and microglia-specific CRHR1 knockout mice. ELA increases excitatory synapse number in the PVN of mCRHR1-wild type animals of both sexes while also reducing microglial CD68 expression, and both of these effects are prevented by mCRHR1 deletion. Morphological analyses further reveal that mCRHR1 deletion reduces microglial process volume and process complexity following ELA. Additionally, under ELA conditions, mCRHR1 deletion reduces the size of the third ventricle, while simultaneously increasing microglial lysosomal activity in the ventricular lining. Finally, mCRHR1 deletion produces sex- and context-dependent behavioral alterations, with more pronounced effects on exploratory and anxiety-like behaviors in females. Collectively, these findings identify microglial CRHR1 signaling as a contributor to the effects of ELA on PVN excitatory synapse development and microglial phagocytic capacity, as well as distinct alterations in microglial morphology, third ventricular development, and sex- and context-dependent changes in adult behavior.

## Introduction

Early-life adversity (ELA) is defined as the presence of one or more profound negatively valenced experiences, such as child neglect or abuse, family economic hardship, and exposure to violence (Duffy et al., 2018; Felitti et al., 1998). There is a myriad of research describing the short- and long-term effects of ELA, which include but are not limited to aberrant fear learning (Nieves et al., 2020), increased inflammatory signals (Ehrlich et al., 2016), and increased risk for developing neuropsychiatric disorders, such as depression, later in life (Felitti et al., 1998). With approximately 63.9% of American adults reporting at least one adverse childhood experience (Swedo et al., 2023), it is becoming increasingly important to identify the biological mechanisms of ELA to power future investigations exploring therapeutic interventions.

Animal models have aided in understanding many of the fundamental physiological manifestations of ELA. The limited bedding and nesting (LBN) paradigm in rodents models aspects of the resource scarcity and disrupted caregiving that can occur in adverse early-life environments (Mroue-Ruiz et al., 2024;Walker et al., 2017). Studies using the LBN model have demonstrated increased fragmentation and entropy in maternal care, which are associated with alterations in the developmental trajectory of offspring, including changes in stress-sensitive brain region connectivity, hypothalamic-pituitary-adrenal (HPA) axis function, and adult threat-response behavior (Bolton et al., 2022; Gallo et al., 2019; Garvin and Bolton, 2022).

ELA-induced effects are broad in scope and often dependent on sex. Thus, if ELA exerts its effects through upstream mediators, then these mediators must be both critical to early development and dynamically responsive, insofar as they are capable of sculpting the brain in response to diverse early-life experiences and trigger widespread responses accordingly. Microglia are known for their role in continuously surveying the brain parenchyma to provide immune surveillance and ensure maintenance of homeostasis (Van Rossum and Hanisch, 2004) . More pertinently, during development, microglia take on an active role in sculpting brain circuitry to optimize the needs of the central nervous system through synaptic pruning (Faust et al., 2021; Paolicelli et al., 2011; Schafer et al., 2012; Weinhard et al., 2018). Thus, with their ability to dynamically interact with the brain environment and their central role in synaptic pruning, microglia are well-positioned to be an upstream mediator of ELA-induced dysfunction. Indeed, prior work has shown that ELA can alter microglial function through changes in morphology, inflammatory profile, phagocytic function, and subsequent synaptic remodeling (Ahmed et al., 2024; Bolton et al., 2022; Garvin et al., 2026; Reemst et al., 2022). Previous work from our lab has demonstrated that ELA impairs microglial pruning of excitatory synapses onto immature corticotropin-releasing hormone (CRH)-expressing neurons in the paraventricular nucleus (PVN) of the hypothalamus, resulting in increased excitatory innervation of PVN-CRH+ neurons and aberrant adult stress responses (Bolton et al., 2022). Notably, only microglia directly contacting CRH+ neurons exhibited deficits in synaptic pruning, suggesting the presence of bidirectional communication between these two cell types.

CRH-expressing neurons in the PVN initiate activation of the HPA axis (Herman et al., 2016). Microglia express corticotropin-releasing hormone receptor 1 (CRHR1), through which they can sense and respond to CRH signaling (Du et al., 2010; Stevens et al., 2003; Wang et al., 2002a). However, the role of microglial CRHR1 (mCRHR1) signaling in mediating the effects of ELA on microglial function and neural circuit development remains unknown. Considering our prior findings, we hypothesized that mCRHR1 signaling contributes to ELA-induced alterations in microglial function and neural circuit development.

## Material and Methods

### Animals

All animal experiments were conducted in accordance with National Institutes of Health (NIH) guidelines and with approval from the Georgia State University Animal Care and Use Committee. All mice were housed in a standard ACS mouse cage (34.3 cm x 29.2cm x 15.5 cm) with a shelter and a diamond twist for enrichment. Male and female mice were held in a temperature- and noise-controlled environment on a 12-hour light/dark cycle with *ad libitum* access to food and water. Mouse lines used in this study were on a C57BL/6J background, and included CX3CR1-BAC-Cre^+/-^ (GENSAT; MMRRC stock #036395-UCD; obtained from Dr. Staci Bilbo, Duke University) and CRHR1^fl/fl^ (obtained from Dr. Jan Deussing, Max Planck Institute of Psychiatry). Male CX3CR1-Cre^+/-^::CRHR1^fl/fl^ mice were bred with female CX3CR1-Cre^-/-^::CRHR1^fl/fl^ mice to obtain F1 offspring that either have a microglia/macrophage-specific corticotropin-releasing hormone receptor 1 knockout (mCRHR1-KO) genotype or wild-type (mCRHR1-WT) genotype (∼50%/50% ratio; n=8-9 per group).

### Limited Bedding and Nesting Paradigm

The limited bedding and nesting (LBN) paradigm was used as a model for ELA. This paradigm has been extensively validated as a significant inducer of developmental stress by mimicking a low-resource environment and disrupting maternal care (Bolton et al., 2022b; Gallo et al., 2019; Mroue-Ruiz et al., 2024; Walker et al., 2017) . Once pregnant, dams were placed in a quiet room with controlled humidity and temperature. Mice were randomly assigned to control (CTL) or ELA conditions during postnatal days (P)2-10. The CTL environment included a standard amount of 220 g corn cob bedding and one full square of cotton nesting material. The ELA environment received half of the standard amount of bedding and nesting material, and an additional mesh platform (25 x 19 cm, cat. #4700313244; McNichols Co., Atlanta, GA) placed approximately 2.5 cm above the bedding floor, to prevent the dams from accessing the corn cob bedding to compensate for limited nesting material. On the morning of P10, brains used for synapse and microglial morphology quantifications were collected following transcardiac perfusions. Other animals used for behavioral studies were transferred to standard cages and moved back to the main colony room on P10, and were weaned at P21.

### Microglial Isolation

Microglial isolation for genotype validation was conducted in adult mice aged 2-6 months (P60-180). Microglia were isolated using magnetic activated cell sorting (MACS), with CD11b beads (cat. #130-049-601, Miltenyi Biotec) as described by Bordt and colleagues (Bordt et al., 2020).

Briefly, mCRHR1-WT and mCRHR1-KO littermates were perfused with cold HBSS without Ca2^+^, Mg2^+^ and Phenol Red (cat. #14175-145, ThermoFisher Scientific). Following extraction, the brain was mechanically homogenized and chemically lysed into a single-cell suspension. Then, single-cell solutions were incubated with anti-CD11b magnetic beads, and microglia (CD11b+) were separated from the rest of the cells (CD11b-) on columns placed on a magnet. Both isolated fractions were pelleted and stored in PBS at -80°C until used for qPCR or Western blot.

### Genetic Validation of mCRHR1-KO Mice

The efficacy and specificity of our microglial CRHR1-KO were validated using reverse transcription-quantitative polymerase chain reaction (RT-qPCR). The resulting positive fraction (microglia) and negative fraction (all other CD11b-negative cells) were compared between mCRHR1-KO and mCRHR1-WT mice. RNA was extracted using the RNeasy Mini Kit (cat. #74104, Qiagen), followed by cDNA synthesis using the Verso cDNA Synthesis Kit (cat. #AB1453B, Thermo Scientific). qPCR was performed under standard conditions using SYBR^TM^ Green Universal Master Mix (cat. #43-091-55), with an annealing temperature of 60°C for 40 cycles.

**Table 1.**
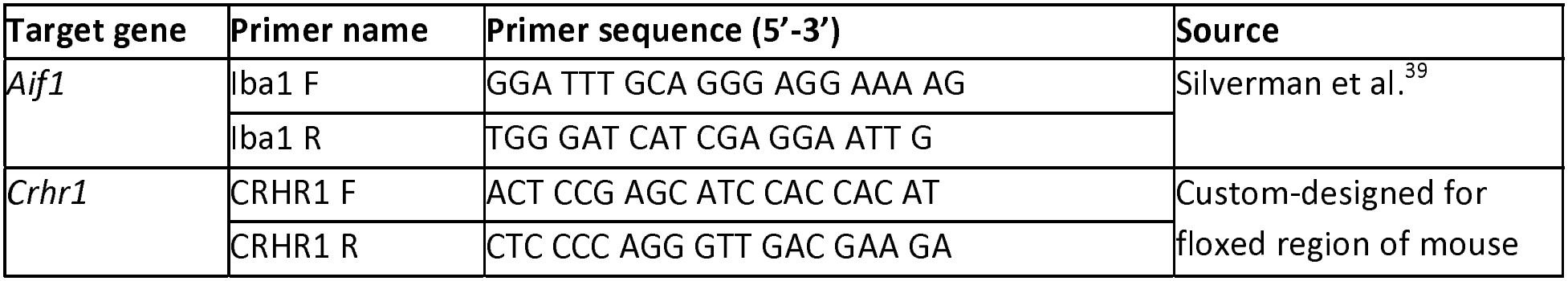
Primer Sequences for qPCR.

### Brain Collection

Euthasol (Patterson Veterinary, VIRBAC Animal Health) was used for animal euthanasia (i.p., 390 mg/kg). After the animals were unresponsive, transcardiac perfusions were performed using 1x phosphate-buffer saline (PBS; pH = 7.4) and 4% paraformaldehyde (PFA). Brains were extracted and post-fixed in 4% PFA in 0.1 M PBS at 4°C for at least three hours. They were then transferred to a 15% sucrose solution at 4°C and left overnight or until sunk. The following day, the brains were transferred to 30% sucrose 4°C and left overnight or until sunk. Brains were rapidly frozen in 2-methylbutane (∼30 s) while being kept on dry ice and were then stored at -80 °C in 1.5-mL Eppendorf tubes until sectioned. A Leica CM1860 cryostat was used to section the brains into 25-µm-thick coronal slices. Brain slices were stored in antifreeze at -25°C for cryo-preservation until processed for immunohistochemistry.

**Table 2.** Primary and Secondary Antibody Information.

| **Primary antibody** | **Source** | **Secondary antibody** | **Source** |
|---|---|---|---|
| Guinea pig anti-vGlut2 (1:12,000) | Millipore Sigma<br>Ca t#AB2251-1 | Donkey anti-guinea pig IgG-594 (1:1,000) | Jackson ImmunoResearch Cat. #NC0452490 |
| Rabbit anti-PSD95<br>(1:1,000) | Invitrogen/ ThermoFisher<br>Cat#51–6900 | Donkey anti-rabbit IgG-488<br>(1:1,000) | Invitrogen/ThermoFisher<br>Cat# A-21206 |
| Rat anti-CD68<br>(1:2,000) | Biolegend/ Fisher<br>Cat #50–164-936 | Donkey anti-rat IgG-647<br>(1:1,000) | Jackson ImmunoResearch<br>Cat. #712–605-153 |
| Rabbit anti-P2RY12<br>(1:2,000) | AnaSpec<br>Cat. #AS-55043A | Donkey anti-rabbit IgG-568<br>(1:1,000) | Invitrogen Life Technologies<br>Cat # A10042 |

### Immunohistochemistry

Initially and throughout the immunohistochemistry procedure, tissue was washed three times in five-minute intervals in 0.3% Triton X-100 phosphate buffer solution (PBS-T; pH = 7.4). Then, the brain sections were incubated in 0.5% Triton X-100 PBS-T for 30 minutes for increased permeabilization. Upon repeating the 0.3% PBS-T washes, the tissue was blocked using 5% normal donkey serum (NDS) for a full hour at RT. A mix of the primary antibodies and 2% NDS solution was made, in which the animals were stained at RT for 30 minutes, and then left on an orbital shaker overnight at 4°C.

The tissue was washed three times in 0.3% PBS-T the next day and prepared for incubation with secondary antibodies. Similarly, a mix of the secondary antibodies and 2% NDS was made, in which the brain tissue was incubated for three hours at RT. After the incubation period, the tissue was washed three times in PBS-T. Finally, the sections were stained with 4N,6-diamidino-2-phenylindole (DAPI), followed by a quick swirl in deionized water before being put back in PBS-T. The final stained slices were left floating in PBS-T at 4°C and mounted within a week of immunohistochemistry. The sections were mounted onto gelatin-coated slides and coverslipped with Fluoromont-G (cat# 00–495802, Invitrogen/ThermoFisher). Tissue was covered by aluminum foil throughout the immunohistochemistry experiment and during storage due to light sensitivity of fluorescent immunostaining.

### Image Acquisition

The PVN was imaged bilaterally on a 20x and 63x objective for morphometric analyses and synapse quantification, respectively, using a Zeiss LSM-780 confocal microscope. The whole PVN was imaged for microglial morphometric analyses and microglial phagocytic capacity. For synapse quantification, the mediodorsal parvocellular PVN (mpdPVN) was imaged, due to its enrichment in CRH-expressing neurons and the limited field of view at the higher magnifications required to resolve synaptic puncta. For all analyses, the region of interest (ROI) was manually drawn around the PVN or mpdPVN using Imaris 10.2.0 (Bitplane, Zurich, Switzerland). The third ventricle (3V) was imaged on a 20x objective to quantify microglial volume and phagocytic capacity in the 3V cell lining.

### 20X Confocal Images

Images consisted of a 10-μm z-stack at 1-μm intervals and a size of 424.68×424.68 μm. Other settings were 12-bit depth, 1024×1024 pixel frame size, and bidirectional scanning.

### 63X Confocal Images

Images consisted of a 10-μm z-stack at 0.5-μm intervals and a size of 134.82×134.82 μm. Other settings were 12-bit depth, 1024×1024 pixel frame size, and bidirectional scanning.

### Image Analysis

#### Microglial Morphometry

P2RY12^+^ microglia whole surface volume was reconstructed using background subtraction, 0.750-μm surfaces detail, and 1.50-μm diameter of largest sphere which fits into the object. Threshold for background subtraction was adjusted manually as needed for each image, and any captured background noise was filtered through the Number of Voxels filter type. This allowed for the measurement of whole surface microglial volume, as well as other manipulations for phagocytic capacity and morphometric analyses. Microglial somata were isolated by using the native Imaris machine-learning tool to recognize DAPI staining within the microglial surface. These reconstructed somas were then imported into Sholl intersections analyses to provide detailed morphometric analyses including soma volume, segment volume, process thickness, branch points, and maximum filament length. Exclusion criteria for Sholl intersection analysis included microglia with processes truncated by the image borders or with soma that could not be reliably segmented during the automated soma segmentation process. Additionally, CD68^+^ lysosomes within microglia were reconstructed as a surface and measured in volume. CD68^+^ lysosomal volume was reconstructed using background subtraction, 0.500-μm surfaces detail, and 3.00-μm diameter of largest sphere which fits into the object. Threshold for background subtraction and filtering of background noise was adjusted manually as needed for each image.

#### Synaptic Puncta Identification

The Spots function within Imaris was used to quantify vGlut2^+^ and PSD95^+^ puncta individually. The Imaris Coloc function was used to identify colocalized vGlut2^+^ and PSD95^+^ puncta, using a threshold of 0.5, to quantify excitatory synapses.

#### Behavioral Studies

A battery of behavioral tests was performed on a separate cohort of animals in adulthood (P60-100). These included the looming-shadow threat task, open field, and elevated-zero maze, to assess threat responses and anxiety-like behavior, respectively. Behavioral tests were separated by 1-week intervals. Animals were separated by sex at weaning and housed in a 12-hour reverse light cycle room for at least a week before testing. The room where the behavioral assays were conducted was kept under the same conditions of temperature and humidity as the housing room. The day of behavioral testing, animals were allowed a 1-hour habituation period prior to testing in the same room where the behavioral assay occurred. Each apparatus was thoroughly cleaned with 10% ethanol to eliminate odor cues between subjects after each test. The experimenter was blind to experimental groups during all behavioral testing.

#### Looming-shadow threat (LST) task

LST was used to assess the animal’s response to a visual predator-like threat, as described by Daviu and colleagues (Daviu et al., 2020). Prior to the stimulus, mice were habituated to a 43cm x 18cm x 16cm arena containing a plastic, matte black shelter in one corner, and a computer monitor on top for 15 min. During this period, rearing was quantified as an exploratory behavior, which is typically suppressed by anxiety (Sturman et al., 2018). After the habituation period, animals were exposed to the stimulus: a black disk mimicking a shadow, which was static for 3 s, expanded for 2 s, and then static for another 3 s (Daviu et al., 2020). Stimulus presentation was done 5 times for each subject, with a break of at least 1 min and 10 s between each trial. Behavioral Observation Research Interactive Software (BORIS) was used for manual behavioral scoring. Animal responses were quantified during the first 10 s following stimulus onset and classified as escape, freeze, or ignore. Operational definitions of escape include if the mouse enters the shelter in reaction to the stimulus, or even if the mouse ran towards the shelter but did not go in (i.e., intended escape). Freezing is defined as the behavior where the mouse remains motionless for at least 1 s after the stimulus begins. An ignore reaction was defined as the lack of any freezing or escaping behaviors. Additional measures included the latency to react to the stimulus, latency to escape, and the number of fecal boli left in the arena after the task. The results are presented as the average of the 5 trials for each animal.

### Open field test (OFT)

Upon finishing the LST behavioral assay, mice were allowed a 7-day rest period before proceeding with OFT. The OFT was conducted in a 43 cm × 43 cm x 30 cm arena (cat# ENV-515S-A, Med Associates Inc, Fairfax, VT, USA). Their movement throughout the arena was tracked with Med Associates tracking software (Med Associates Inc). Using this software, the total area was divided into 225 squares, with 64% of the outermost squares classified as the “surround” zone and 36% of the innermost squares classified as the “center” zone. Tendencies to avoid the center were considered indicative of anxiety-like behavior, and total distance traveled was used as an assessment of locomotor activity^6^.

### Elevated-zero maze (EZM)

The EZM was the final assessment in the sequence of behavioral studies. The EZM apparatus consists of a circular shape with a diameter of 47.5 cm, and a width of 5.5 cm. It sits at a height of 25 cm, and the open and closed spaces are distributed equally along the surface. Total distance traveled was used as an indicator of locomotor activity, whereas the percentage of time and distance spent in the open arms were used as a metric of anxiety-like behavior. All variables were obtained through the Any-Maze tracking software (Stoelting Co., Wood Dale, IL, USA).

### Fat and lean mass composition

Fat and lean mass were measured using an EchoMRI one week after the last behavioral task. Each mouse was scanned twice, and values were averaged between scans. The lean and fat mass are presented as a percentage of total body weight.

### Statistics

The independent variables in this study include genotype, sex, and ELA. GraphPad Prism software v10.6 (GraphPad, San Diego, CA, USA) was used to perform all statistical analyses. A trend is defined as p≤0.1, and the significance threshold as p<0.05. The independent variables were initially analyzed through a 3-way ANOVA. If significant or trend for interactions with sex were present, the data were split by sex and analyzed separately through 2-way ANOVAs, followed by Šídák’s post hoc tests to further distinguish between the groups for a genotype x ELA interaction. If no interaction with sex was present, but other independent variables showed a significant or trend for an interaction, the data were consolidated by sex and analyzed through a 2-way ANOVA, followed by Šídák’s post hoc tests. Grubbs’ test (α = 0.05) was used to detect and remove outliers from the data set. All analyses were conducted blindly.

## Results

### The mCRHR1-KO modification results in decreased expression of mCRHR1

To investigate the role of microglial CRHR1 (mCRHR1) in the phenotypic effects of ELA, we generated a novel transgenic mouse line with homozygous deletion of mCRHR1 (mCRHR1-KO) (Fig. 1A). To verify the accuracy and efficacy of mCRHR1, we purified microglia from brain tissue with MACS (Fig. 1B), as shown by the successful enrichment of the microglial gene Aif1 (codes for IBA1; 2-way ANOVA, main effect of cell type, F(1, 10)=17.78, p=0.002); Fig. 1C). The isolated microglia (CD11b+) exhibit increased relative expression of *Crhr1*, the gene encoding for CRHR1, when compared to other cells in the brain overall (CD11b-), but mCRHR1-KO reduces this expression in microglia (2-way ANOVA, trend for a Genotype x Cell Type interaction, F(1, 12)=3.171, p=0.1; post hoc test, CD11b+ mCRHR1-WT vs. mCRHR1-KO, p=0.0337, mCRHR1-WT CD11b- vs. CD11b+, p=0.0005, mCRHR1-KO CD11b- vs. CD11b+, p=0.02; Fig. 1D), without altering expression in CD11b- cells. Overall, these results suggest that mCRHR1-KO successfully decreases the expression of *Crhr1* in microglia.

**Figure 1.**
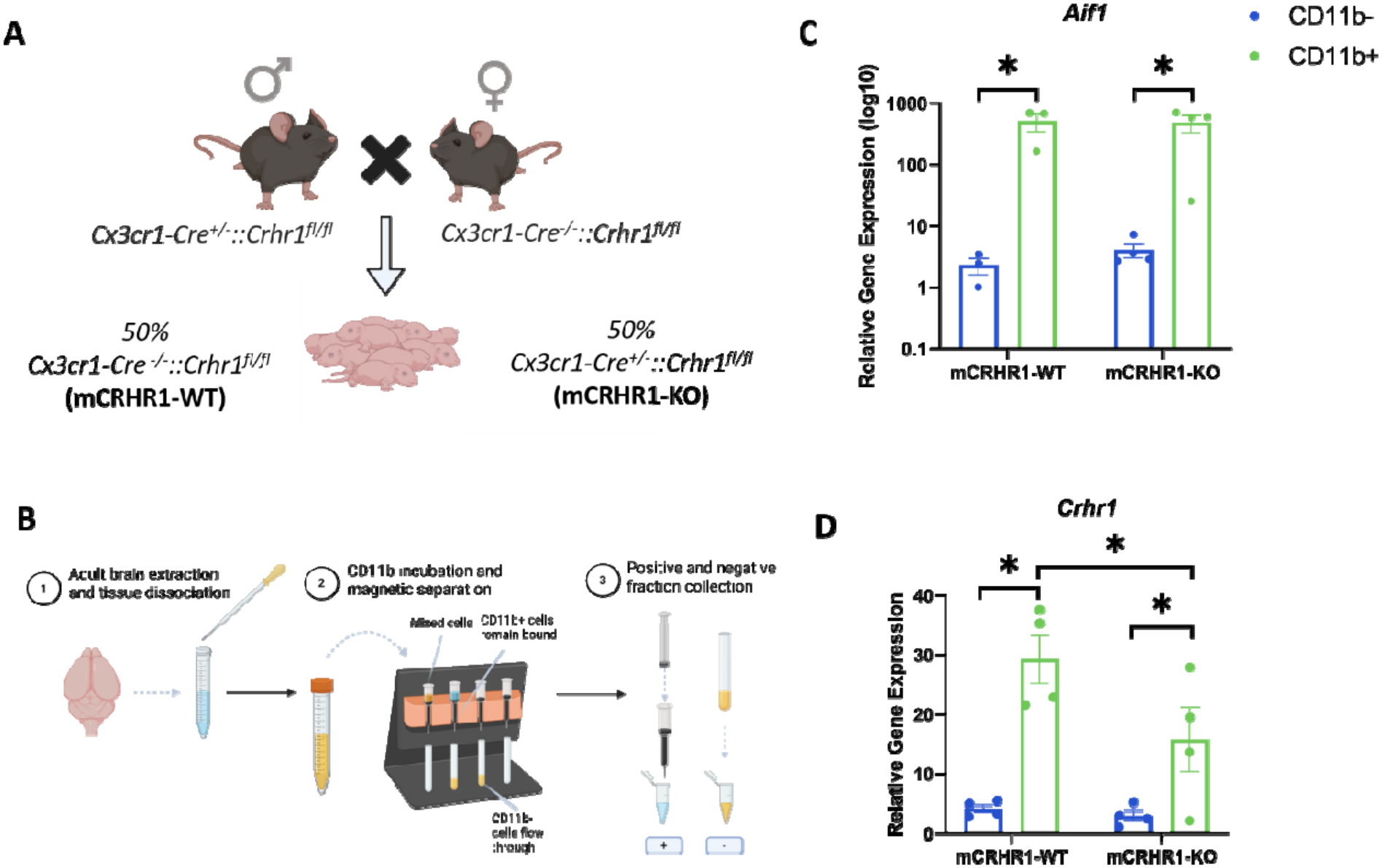
Breeding scheme and mCRHR1-KO validation. (A). Cx3cr1-Cre^+/-^::Crhr1^fl/fl^ males were crossed with Cx3cr1-Cre^-/-^::Crhr1^fl/fl^ females to produce mixed litters of mCRHR1-WT and mCRHR1-KO. (B) Schematic of MACS. The whole brain was extracted and homogenized. The single-cell suspension was incubated with CD11b magnetic beads, and microglia were magnetically separated (CD11b+) from the rest of the cells (CD11b-). (C) Relative gene expression of Aif1. The CD11b+ fraction shows enrichment of the gene for IBA1 (Aif1). (D) Relative gene expression of Crhr1. The CD11b+ fraction shows higher expression of the gene for CRHR1 (Crhr1) than the CD11b- fraction, and mCRHR1-KO results in a decrease in Crhr1 expression only in CD11b+ cells. n= 3-4 mice per group. Data are mean ± SEM. *p < 0.05.

### Deletion of mCRHR1 prevents the ELA-induced increase in excitatory synapse number and decrease in microglial phagocytic capacity

Previous work from our lab has shown that ELA increases the number of excitatory synapses onto CRH-expressing neurons in the mpdPVN by impairing microglial synaptic pruning, specifically in males (Bolton et al., 2022; Garvin and Bolton, 2022). Here, we wanted to test whether mCRHR1 mediates these effects by measuring the number of colocalized vGlut2^+^ and PSD95^+^ puncta in the mpdPVN, and by quantifying the lysosomal marker CD68 in microglia as an indicator of microglial phagocytic capacity at the end of the ELA experience at P10 (**Fig. 2A-E**). We replicated the previously reported ELA-induced increase in mpdPVN excitatory synapse counts in mCRHR1-WT mice, although this time in both males and females (3-way ANOVA, interaction of Genotype x ELA, F(1,62)=8.456, p=0.005; post hoc test, p<0.05; **Fig. 2D**). Notably, mCRHR1-KO prevents this increase, indicating that mCRHR1 may be necessary for the effects of ELA on excitatory synapse number (post hoc test, p<0.05; **Fig. 2D**). Furthermore, when measuring the volume of CD68^+^ lysosomes normalized by P2RY12^+^ microglial volume as a proxy for microglial phagocytic capacity, the opposite trend is observed, where ELA decreases phagocytic capacity in mCRHR1-WT microglia and mCRHR1-KO preserves this capacity in ELA conditions (3-way ANOVA, interaction of Genotype x ELA, F(1, 56)=4.333 P=0.04; post hoc test, p=0.07; **Fig. 2F**).

**Figure 2.**
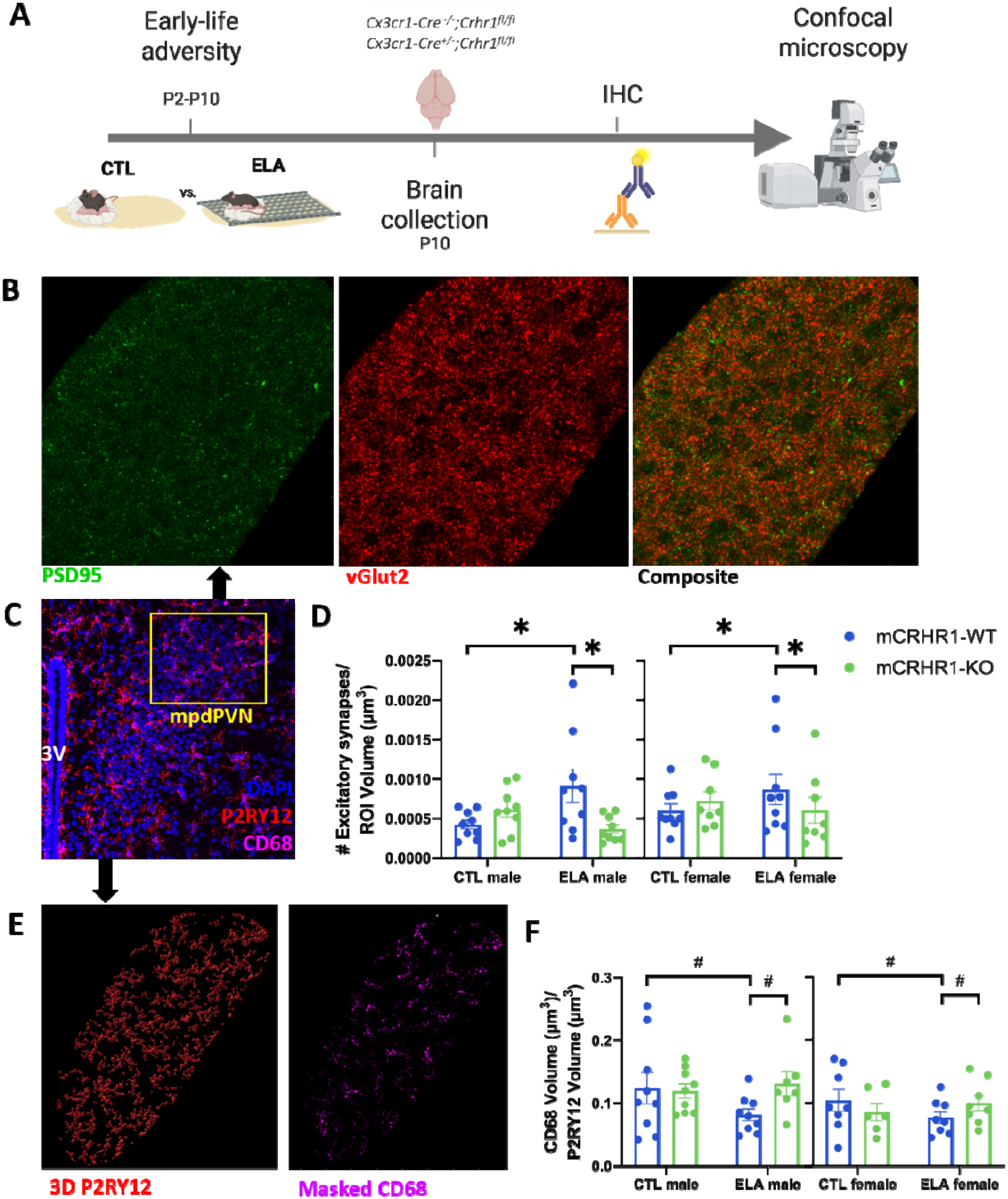
mCRHR1-KO prevents the ELA-induced increase in excitatory synapses and decrease in microglial CD68 expression in the PVN of both males and females. (A) Schematic of experiment timeline. (B) Representative confocal images of excitatory synaptic puncta PSD95 (green) and vGlut2 (red), and a composite image that is used for quantifying colocalized puncta within the mpdPVN. (C) A representative confocal composite image of the entire PVN showing DAPI (blue), P2RY12^+^ (red) microglia, and CD68^+^ (magenta) lysosomes, used for microglial phagocytic capacity measurements. The yellow box represents the ROI for the mpd image used for excitatory synapse quantification, relative to the rest of the PVN. (D) Number of colocalized puncta that satisfy the criteria for synapses (in Imaris software) normalized by PVN ROI volume. ELA increases the number of excitatory synapses in mCRHR1-WT animals, and mCRHR1-KO prevents this increase, in both male and female pups at P10. (E) 3D reconstructed P2RY12^+^ microglia masked onto CD68^+^ lysosomes to quantify phagocytic capacity. (F) CD68^+^ lysosomal volume volume divided by P2RY12^+^ volume, representing microglial phagocytic capacity. ELA reduces microglial phagocytic capacity in mCRHR1-WT animals, whereas mCRHR1-KO preserves microglial phagocytic capacity in ELA conditions. n = 7-9 per group. Data are means ± SEMs; *p<0.05, ^#^p<0.1.

### Deletion of mCRHR1 decreases microglial complexity following ELA

Morphology represents an important dimension of microglial phenomics and has been shown to be associated, to some extent, with their functional state (Paolicelli et al., 2022). Given the changes in excitatory synapses and microglial phagocytic capacity that we described previously, we sought to investigate whether mCRHR1 signaling also influences microglia at the morphological level. We initially analyzed the per-cell average volume of P2RY12^+^ microglia within the PVN and found that, under ELA conditions, deletion of mCRHR1 results in decreased microglial volume (3-way ANOVA, Genotype x ELA interaction, F(1, 58)=5.258, p=0.03; post hoc test, trend for ELA mCRHR1-WT vs. mCRHR1-KO, p=0.1, mCRHR1-KO CTL vs. ELA, p=0.006; **Fig. 3A-B**). To pinpoint which cellular component is responsible for this decrease, we separately quantified soma and process volume (**Fig. 3C**). While we do not observe a difference in soma volume, process volume is decreased in the same pattern as the total microglial volume (3-way ANOVA, Genotype x ELA interaction, F(1, 58)=5.497, p=0.02; post hoc test, trend for ELA mCRHR1-WT vs. mCRHR1-KO, p=0.1, mCRHR1-KO CTL vs ELA, p=0.006; **Fig. 3D-E**). This suggests that changes in microglial process volume, rather than soma volume, account for the observed differences in overall microglial volume.

**Figure 3.**
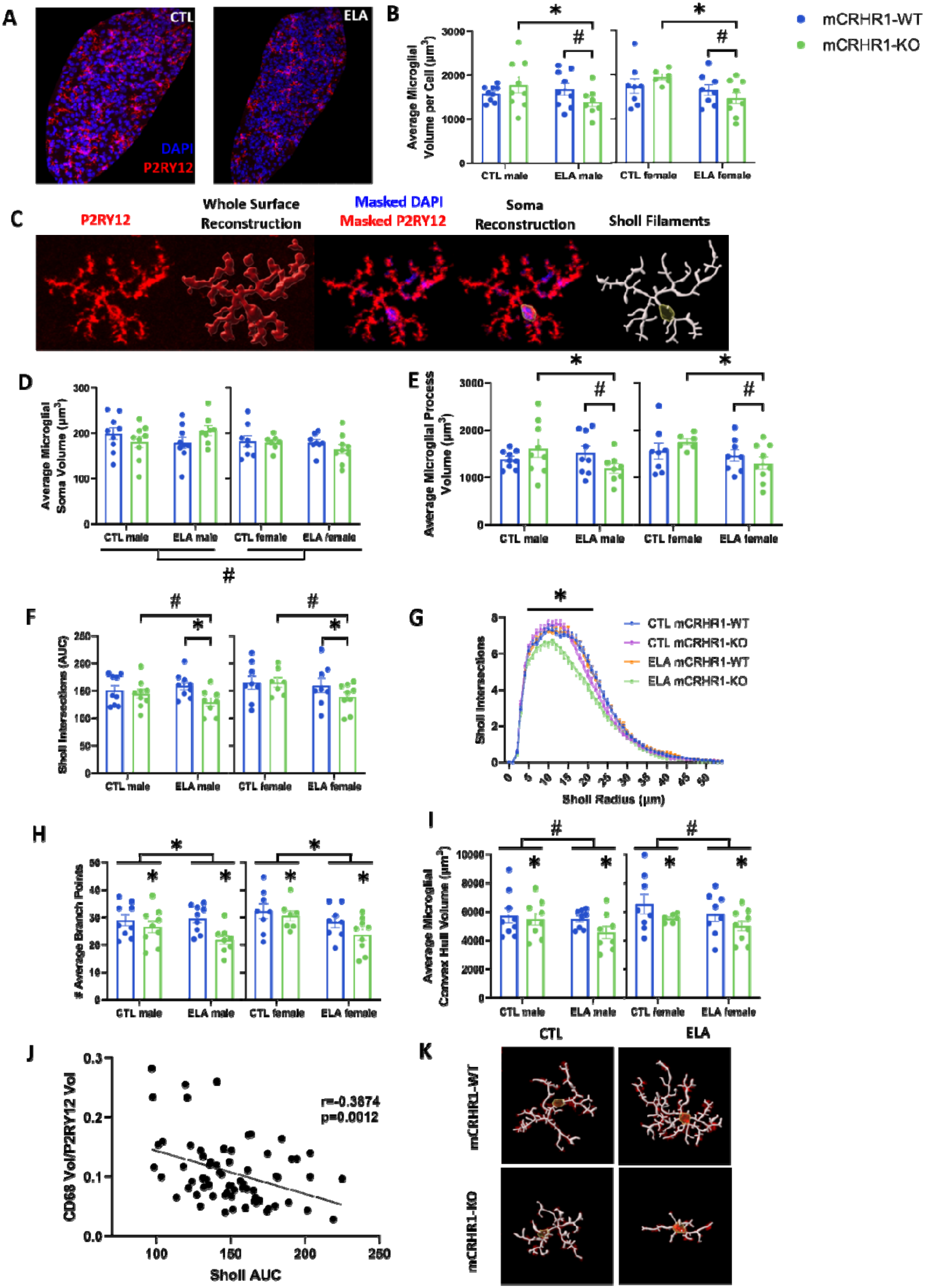
ELA and mCRHR1 regulate microglial morphology in the PVN. (A) Representative composite confocal images of DAPI (blue) and P2RY12 (red) of the PVN used for quantifying microglial volume and subsequent morphological analyses in Imaris. (B) Average per-cell P2RY12^+^ microglial volume in the hypothalamic PVN. The combination of ELA and mCRHR1-KO decreases average P2RY12^+^ volume. (C) Schematic of Imaris methodology used for microglial morphometric analyses. P2RY12^+^ microglial whole surface was initially 3D-reconstructed. The reconstructed surface was masked onto DAPI and P2RY12 channels. Microglial somas were reconstructed using native Imaris machine learning that recognizes colocalization of DAPI nuclei with P2RY12^+^ signal and reconstructs a surface that represents the soma. Reconstructed somas were imported into Sholl intersection analyses for detailed morphometry. (D) Average per-cell microglial soma volume. No significant differences are observed in average microglial soma volume across any groups, except for an overall decrease of microglial soma volume in females vs. males. (E) Average per-cell microglial process volume. The combination of ELA and mCRHR1-KO decreases microglial process volume. (F) Sholl intersections area under the curve (AUC), representing a single numerical value that measures the overall microglial branching pattern. mCRHR1-KO reduces Sholl AUC in the presence of ELA in both males and females. (G) Sholl intersections graph showing how many microglial segment branches cross each concentric circle drawn around the soma at increasing distances of 1-**μ**m intervals. mCRHR1-KO decreases the number of intersections at radii 5-6 and 12-14 **μ**m from the soma following ELA. ELA mCRHR1-KO are less complex compared to all other groups at radii 15-16 **μ**m from the soma. ELA mCRHR1-KO microglia are less complex relative to WT microglia at radii 17-19 and 21-22 **μ**m from the soma. (H) Average branch points, representing locations where microglial processes split into two or more branches. Both ELA and mCRHR1-KO decrease average microglial branch points. (I) Convex hull volume, representing the volume of the average territory covered by each microglia. mCRHR1-KO significantly decreases convex hull volume, while ELA tends to decrease it as well. (J) Correlation graph of Sholl AUC and CD68^+^ volume normalized by P2RY12^+^ volume. Sholl AUC and microglial phagocytic capacity are negatively correlated with each other. (K) Representative images of microglia with reconstructed morphology for each experimental group. n = 7-9 per group. Data are means ± SEMs; *p<0.05, ^#^p<0.1.

To further characterize the changes in microglial process volume, we next assessed microglial process complexity by reconstructing microglial branching through Sholl intersections analysis (**Fig. 3C**). When measuring the area under the curve (AUC) of Sholl filament intersections as an overall measure of branching complexity, we find that mCRHR1-KO decreases the amount of Sholl intersections following ELA (3-way ANOVA, trend for an interaction of Genotype x ELA, F(1, 59)=2.453, p=0.1; post-hoc test, trend for mCRHR1-KO CTL vs. ELA p=0.1; ELA mCRHR1-WT vs. mCRHR1-KO, p=0.03; **Fig. 3F**). To better understand the spatial distribution of these morphological changes, we examined Sholl intersections at individual radii to determine where along the processes these differences were occurring. We find that the effects of ELA and mCRHR1 genotype on Sholl intersections vary across radii (3-way ANOVA, trend for a Sholl Radius x ELA x Genotype interaction, F(3.075, 193.7)=2.313, p=0.08; **Fig. 3G**). Post hoc Šídák’s multiple comparisons revealed decreased intersections in ELA mCRHR1-KO microglia compared with CTL mCRHR1-KO microglia at radii of 5-6 *μ*m and 12-14 *μ*m from the soma. At radii 15-16 *μ*m from the soma, ELA mCRHR1-KO microglia exhibited significantly fewer intersections than all other groups. This difference remained significant relative to CTL mCRHR1-WT and ELA mCRHR1-WT microglia at radii 17-19 and 21-22 *μ*m from the soma (**Fig. 3G**). Similarly, additional filament measurements reveal that both ELA and mCRHR1-KO decrease the number of overall microglial branching points (3-way ANOVA, main effect of Genotype, F(1, 59)=7.532, p=0.008, main effect of ELA, F(1, 59)=6.170, p=0.02; **Fig. 3H**) and the average territory (i.e., convex hull) that each microglia covers (3-way ANOVA, main effect of Genotype, F(1, 57)=4.939, p=0.03, trend for main effect of ELA, F(1, 57)=3.101, p=0.08; **Fig. 3I**).

To better understand how our morphological findings relate to the changes we previously saw in microglial phagocytic capacity, we correlated overall microglial complexity (Sholl AUC) with microglial phagocytic capacity (CD68 Vol/P2RY12 Vol), and found a negative correlation between the two variables (Pearson r=-0.3874, p=0.001; **Fig. 3J**). Our results show that mCRHR1 deletion, under ELA conditions, decreases average P2RY12+ microglial process volume in the PVN, while also decreasing microglial complexity (**Fig. 3K**). Interestingly, microglial complexity is negatively correlated to microglial phagocytic capacity, suggesting that reduced process complexity is associated with greater phagocytic capacity.

### Deletion of mCRHR1 alters microglial phagocytic capacity in the 3V lining and ventricular size

When imaging our immunolabeled tissue sections, we observed an unusual heterogeneity in the size of the third ventricle (3V) neighboring the PVN. Given the 3V’s role in neuroendocrine regulation and its established interaction with CRH (Fekete and Lechan, 2014; Prevot et al., 2018; Rodríguez et al., 2010; Veening and Barendregt, 2010), we sought to quantify whether ELA and/or mCRHR1-KO drove the differences we blindly observed. We first measured the cross-sectional area of the 3V at the level of the PVN in P10 coronal brain sections using ImageJ. Indeed, we find that mCRHR1-KO decreases total 3V area following ELA, in both males and females (3-way ANOVA, trend for a Genotype x ELA interaction, F(1, 59)=2.860, p=0.1; post hoc test, p=0.004; **Fig. 4A-B**). We separated the 3V lumen and cell lining to determine whether these compartments were differentially affected (**Supplementary Fig. 2A**). Both compartments exhibited a similar pattern, with mCRHR1 deletion associated with decreased area under ELA conditions (Cellular Lining: 3-way ANOVA, trend for a Genotype x ELA interaction, F(1, 59)=2.860, p=0.1; post hoc test, p=0.006; Lumen: 3-way ANOVA, trend for a Genotype x Sex x ELA interaction, F(1, 57)=3.229, p=0.08; 2-way ANOVA within males, trend for Genotype x ELA interaction, F(1, 29)=3.228, p=0.08; post hoc test, mCRHR1-KO CTL vs. ELA, p=0.03, ELA mCRHR1-WT vs. mCRHR1-KO, p=0.08; 2-way ANOVA within females, trend for main effect of Genotype, F(1, 28)=2.880, p=0.1, trend for main effect of ELA, F(1, 28)=3.678, p=0.07; **Supplementary Fig. 2B-C**).

**Figure 4.**
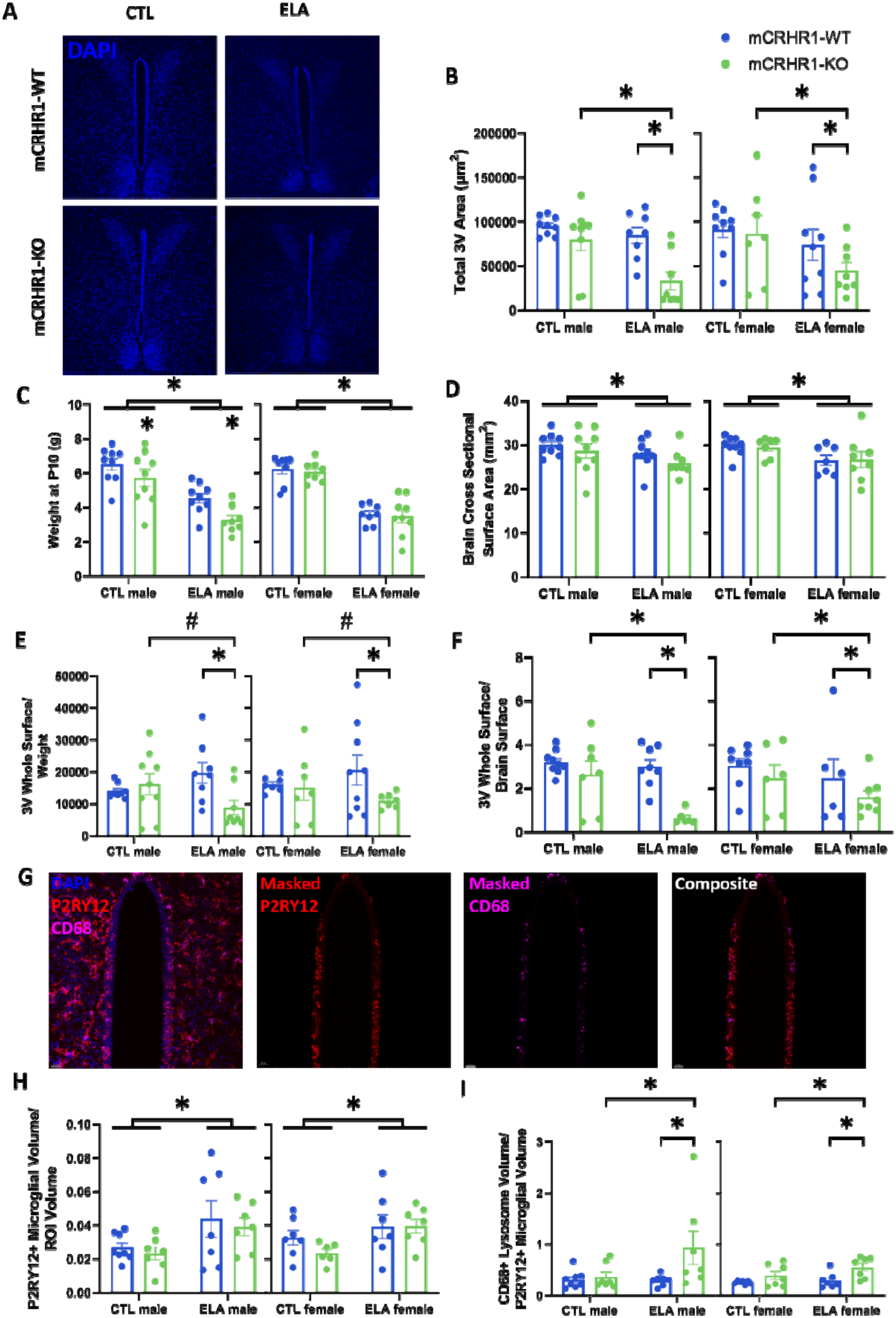
The combination of mCRHR1-KO and ELA reduces 3V surface area, pup body weight, and overall brain cross-sectional area. (A) Representative epifluorescence images of the third 3V labeled with DAPI (blue) across experimental groups. (B) Total 3V cross-sectional area measured in ImageJ. mCRHR1-KO decreases 3V area following ELA in both males and females. (C) Body weight of pups at P10. ELA decreases pup body weight in both males and females, whereas mCRHR1-KO additionally decreases weight in males only. (D) Brain cross-sectional surface area of the whole brain coronal section measured in ImageJ. ELA decreases brain area. (E) 3V whole surface area normalized by P10 pup body weight. The mCRHR1-KO-induced decrease in 3V area in the ELA group persists after normalization by P10 weight. (F) 3V surface area normalized by brain whole surface area. The mCRHR1-KO-induced decrease in 3V area in the ELA group persists after normalization by brain cross sectional area. An additive effect emerges in females, with mCRHR1-KO reducing 3V surface in addition to ELA. (G) Representative 3V confocal images of DAPI (blue), P2RY12 (red), CD68 (magenta). Cellular lining of 3V was segmented as a surface and masked onto P2RY12 and CD68 for microglia phagocytic capacity analysis. (H) P2RY12^+^ microglial volume normalized by 3V volume. ELA increases 3V P2RY12^+^ microglial volume in both males and females. (I) CD68^+^ lysosomal volume normalized to P2RY12^+^ microglial volume. mCRHR1-KO increases CD68 volume relative to P2RY12 volume within the ELA group. n= 4-9 per group. Data are means ± SEMs; *p<0.05, ^#^p<0.1.

Considering that ELA has been associated with reduced body weight during early postnatal development (Eagleson and Levitt, 2025), and that CRH signaling in the CSF and PVN regulates appetite and food intake (Kasckow et al., 2001), we aimed to determine whether ELA and mCRHR1 deletion influence pup body weight at P10. Our results support the prior findings that ELA decreases pup body weight in both male and female pups (3-way ANOVA, trend for Genotype x Sex, F(1, 60)=3.320, p=0.07; 2-way ANOVA within males, main effect of ELA, F(1, 31)=33.58, p<0.0001; 2-way ANOVA within females, main effect of ELA, F(1, 29)=79.38, p<0.0001; **Fig. 4C**). However, in males, mCRHR1 also seems to play a role in body weight regulation, with mCRHR1-KO decreasing total body weight (2-way ANOVA within males, main effect of Genotype, F(1, 31)=7.313, p=0.01; **Fig. 4C**).

Given the mCRHR1-KO-driven reduction in 3V size and the accompanying decrease in pup body weight, we next investigated whether these differences were accompanied by alterations in overall brain size. To assess this, we measured the width and height of coronal brain sections and calculated the corresponding estimated brain cross-sectional surface area (**Fig. 4D; Supplementary Fig. 1D-E**). We found that ELA decreases the estimated brain area in both males and females (3-way ANOVA, main effect of ELA, F(1, 58)=9.307, p=0.0034; **Fig. 4D**). As expected, the measurement of estimated brain area and body weight are positively correlated (Pearson r=0.7175, p<0.0001; **Supplementary Fig. 1F**). This raised the question of whether the reduction in 3V area could be attributed to the overall decrease in brain area or pup body weight. To address this, we normalized the 3V surface area to P10 pup body weight and the estimated brain area (**Fig. 4E-F**). Notably, the same pattern is observed when normalizing to weight (3-way ANOVA, Genotype x ELA interaction, F(1, 55)=5.873, p=0.02; post hoc test, ELA mCRHR1-WT vs. mCRHR1-KO, p=0.002, mCRHR1-KO CTL vs. ELA, p=0.1; **Fig. 4E**). The effects persist following normalization to estimated brain area as well (3-way ANOVA, a trend for a Genotype x ELA interaction, F(1, 50)=2.616, p=0.1121; post-hoc test, p=0.0021; **Fig. 4F**).

Given the mCRHR1-dependent changes in PVN microglial phenotype and lysosomal capacity following ELA, we wanted to investigate whether mCRHR1-induced changes in microglia were present at the level of the 3V, particularly in light of the observed changes in ventricular size (**Fig. 4G**). We measured P2RY12^+^ microglial volume in the 3V cellular lining surface, and we find that ELA increases microglial volume, unlike in the PVN (3-way ANOVA, main effect of ELA, F(1, 48)=11.17, p=0.002; **Fig. 4H**). Interestingly, when measuring CD68^+^ lysosomal volume relative to P2RY12^+^ volume, as a measure of microglial phagocytic capacity, we see that mCRHR1-KO increases microglial phagocytic capacity in the 3V cell lining following ELA, in a pattern distinct from that observed in the PVN (3-way ANOVA, trend for a Genotype x ELA interaction, F(1, 49)=3.504, p=0.07; post hoc test, p=0.02; **Fig. 4I**). These findings raise the possibility that a region-specific mCRHR1-dependent increase in microglial engulfment of 3V lining-associated material may contribute to the reduction in ventricular size following ELA.

**Supplemental Figure 1.**
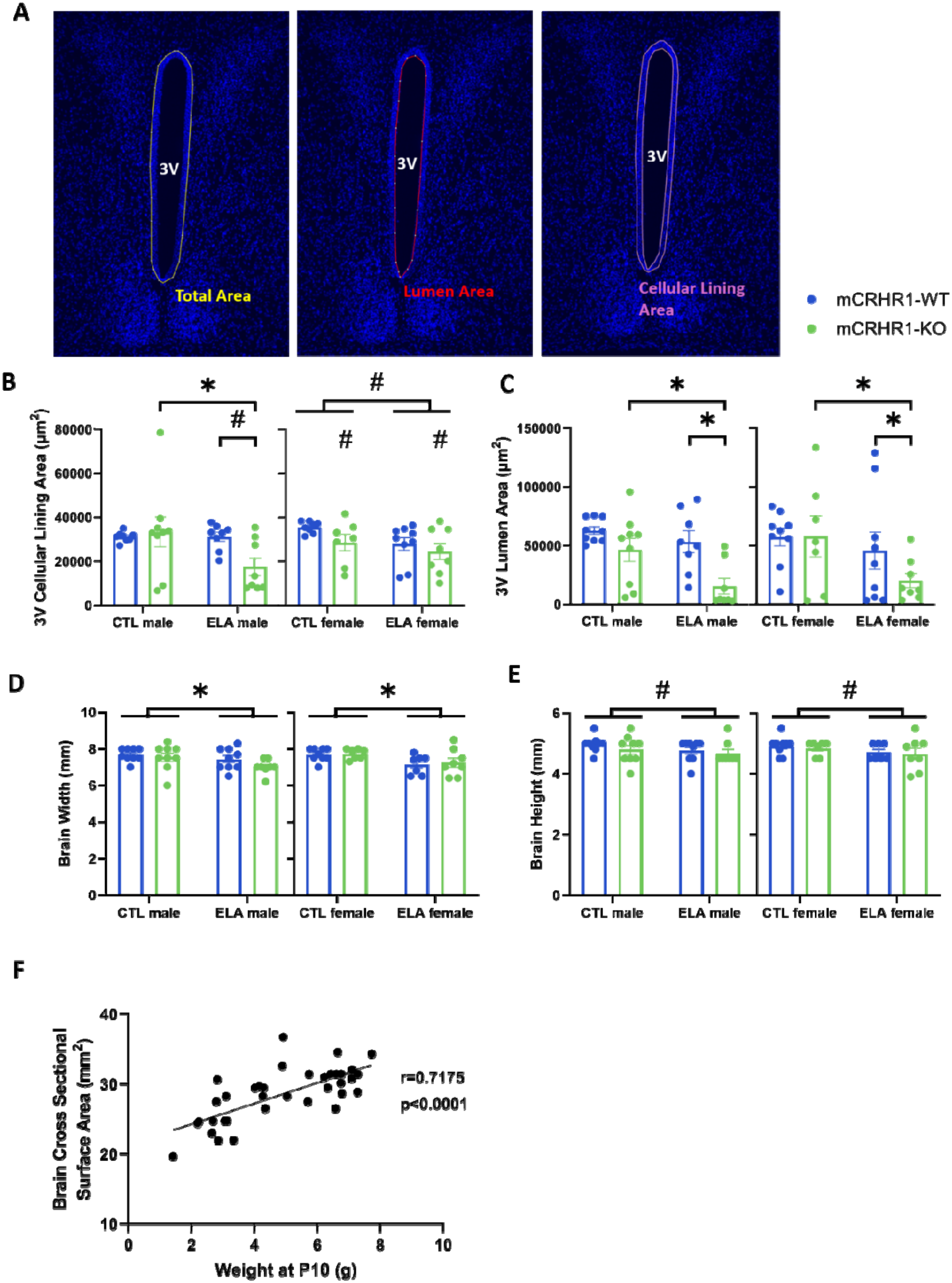
mCRHR1 signaling has context- and sex-dependent effects on 3V and brain surface area. (A) Representative epifluorescence images of the 3V with ROIs drawn around the lumen and cellular lining areas. (B) Area of 3V cellular lining. In males, mCRHR1-KO decreases the surface area of cells lining the 3V but only following ELA. In females, ELA and mCRHR1-KO both decrease the 3V cellular lining area independently. (C) Area of 3V lumen. In males, mCRHR1-KO decreases the area of the lumen, and the effect is more pronounced following ELA. (D) Width of coronal section in unit of mm. ELA decreases in both males and females. (E) Height of coronal section in unit of mm. ELA tends to decrease brain height in both males and females. (F) P10 pup body weight correlated to brain coronal cross-sectional surface area. Pup weight is positively correlated with brain area at P10. n= 4-9 per group. Data are means ± SEMs; *p<0.05, #p<0.1.

### ELA- and mCRHR1-dependent changes in body weight are specific to development

Following the mCRHR1-dependent differences we observed in pups, we wanted to investigate whether these differences persist in adulthood. We measured pup body weight at weaning (P21) and P60 to track longitudinal changes in total body weight in separate cohorts grown up to adulthood for behavioral testing. While the observed ELA-dependent reduction in body weight at P10 persists at P21 (3-way ANOVA, main effect of ELA F(1, 92)=31.58, p<0.0001; **Fig. 4A**), this effect normalizes by P60 (**Fig. 4B**). Instead, at P60, a main effect of sex emerges, with females having lower body weight compared to males (3-way ANOVA, main effect of sex F(1, 90)=140.1, p<0.0001; **Fig. 4B**). mCRHR1-KO no longer has a significant effect on body weight at these later time points. Using EchoMRI, we also assessed adult body composition by quantifying the percentage of total body mass comprised of fat vs. lean mass. Interestingly, ELA has an effect on percent fat in both males and females, but in opposing directions, with adult male mice exhibiting lower percent fat mass and adult female mice exhibiting higher percent fat mass (3-way ANOVA, Sex x ELA interaction, F(1, 59) = 14.26, p=0.0004; 2-way ANOVA within males, main effect of ELA, F(1, 29)=8.500, p=0.007; 2-way ANOVA within females, main effect of ELA F(1, 30)=5.786, p=0.02; **Fig. 4C**). When it comes to percent lean mass, ELA increases the percent lean mass in males, whereas it has no significant effect in females (3-way ANOVA, Sex x ELA interaction, F(1, 56)=6.344, p=0.01; 2-way ANOVA within males, main effect of ELA, F(1, 28)=7.183, p=0.01; **Fig. 4D**). Instead, a genotype-dependent trend emerges in females, with mCRHR1-KO females exhibiting lower percent lean mass (2-way ANOVA within females, trend for main effect of Genotype, F(1, 28)=2.596, p=0.1; **Fig. 4D**). Altogether, these results suggest that the role of mCRHR1 signaling in regulating body weight is mostly specific to early postnatal development, as genotype-dependent effects normalize by adulthood except for mCRHR1-KO females’ decreased percent lean mass. ELA-dependent effects persist at P21, which is typically when mice are weaned from their mothers. However, these also disappear by P60, suggesting that ELA-induced effects normalize by adulthood.

**Figure 5.**
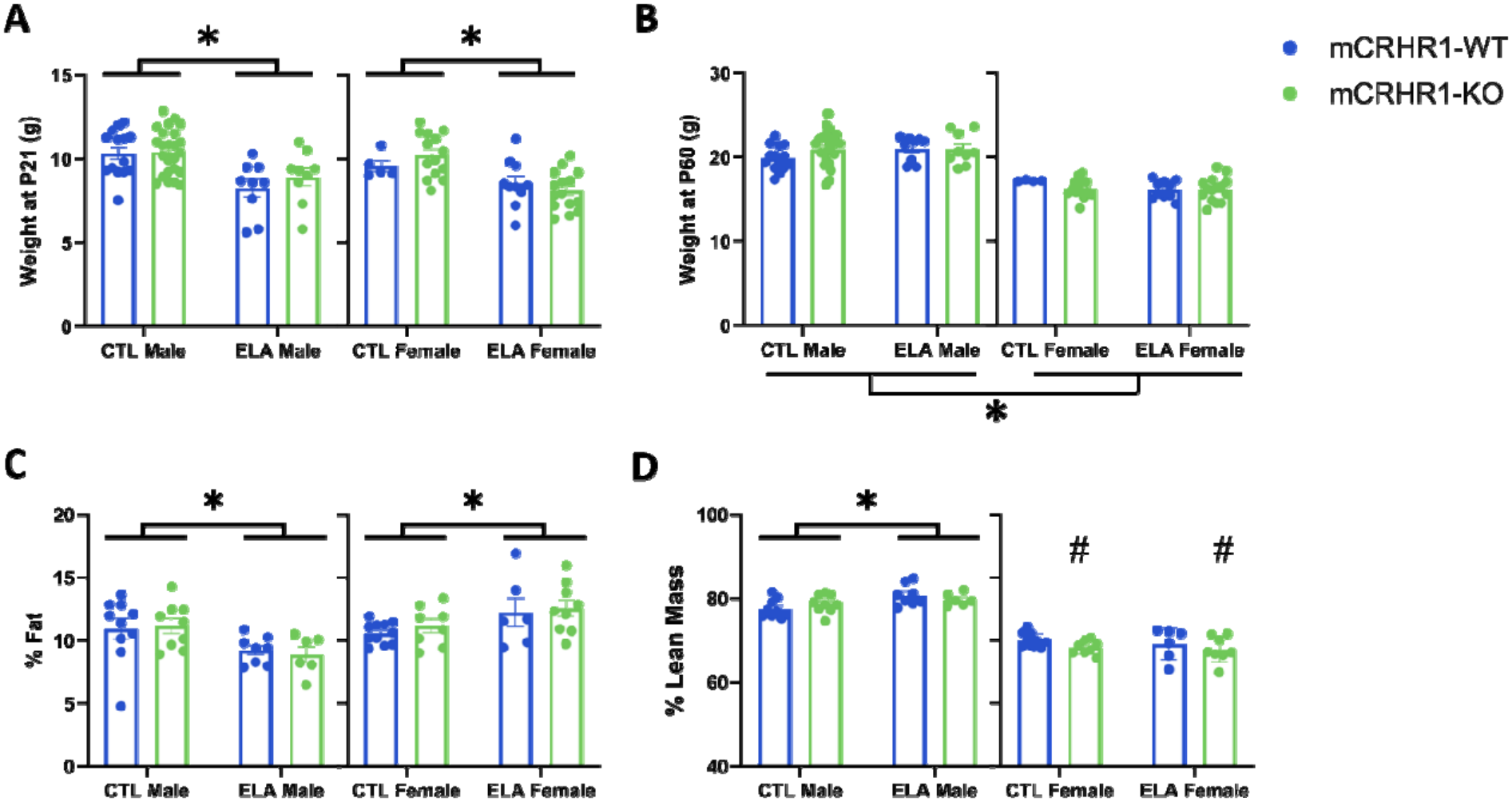
ELA differentially affects body weight and body composition across development in a sex-dependent manner. (A) Body weight of P21 mice in unit of grams. ELA reduces body weight in both males and females. (B) Body weight of P60 mice in unit of grams. ELA-dependent effects disappear, although a main effect of sex is shown, with females having lower body weight compared to males. (C) Percent fat as measured by EchoMRI. ELA decreases percent fat in male adult mice, but increases it in female mice. (D) Percent lean mass as measured by EchoMRI. ELA increases percent lean mass in males, whereas mCRHR1 deletion tends to decrease percent lean mass in females. n= 5-24 per group. Data are means ± SEMs; *p<0.05, ^#^p<0.1.

### mCRHR1 deletion and ELA have sex-dependent effects on threat-response behavior

To better understand the potential long-lasting effects of mCRHR1 deletion and ELA and whether they result in functional behavioral consequences, we assessed the threat response through the looming-shadow threat (LST) task (Fig. 6A-C), which has previously been shown to be dependent on CRH+ neurons residing in the PVN (Daviu et al., 2020), and is altered following ELA (Garvin and Bolton, 2022). Here, we find that ELA does not cause any significant changes in the escape response to the looming-shadow stimulus, although this may be due to a ceiling effect with many animals escaping close to 100% of the time. However, mCRHR1-KO decreases the escape response to the looming-shadow stimulus in females compared to mCRHR1-WT (3-way ANOVA, Genotype x Sex interaction, F(1, 75)=6.692, p=0.01; 2-way ANOVA within females, main effect of Genotype F(1, 36)=7.156, p=0.01; Fig. 6D). Additionally, we find that ELA tends to increase the amount of freezing in males (3-way ANOVA, trend for Genotype x Sex interaction, F(1, 75)=3.910, p=0.05; 2-way ANOVA within males, trend for ELA F(1, 38)=2.571, p=0.1; Fig. 6C, E), but does not induce changes in freezing in females. Instead, in females, mCRHR1 deletion plays a larger role in freezing behavior by increasing the amount of freezing compared to mCRHR1-WT (2-way ANOVA within females, main effect of genotype F(1, 37)=6.590, p=0.01; Fig. 6C, E). A similar pattern is observed in the duration of the freeze, wherein ELA induces an increase in males and mCRHR1-KO in females (3-way ANOVA, Sex x ELA interaction, F(1, 72)=5.851, p=0.02; 2-way ANOVA within males, main effect of ELA, F(1, 36)=5.417, p=0.03; 2-way ANOVA within females, main effect of Genotype, F(1, 36)=4.269, p=0.05; **Fig. 6F**). mCRHR1-KO also increases the percent that females ignore the looming-shadow stimulus (3-way ANOVA, Genotype x Sex interaction, F(1, 71)=6.220, p=0.02; 2-way ANOVA within females, main effect of Genotype, F(1, 35)=6.758, p=0.01; **Fig. 6G**). Interestingly, mCRHR1 deletion increases the latency to react in both sexes (3-way ANOVA, main effect of Genotype, F(1, 75)=5.816, p=0.02; **Fig. 6H**). We also measured the number of unsupported rears during the habituation period at the start of the test as a measure of anxiety-like behavior, and found that mCRHR1-KO tends to increase the number of rears in males, whereas ELA decreases the number of rears in females (3-way ANOVA, trend for a Genotype x Sex interaction, F(1, 74)=3.501, p=0.07; 2-way ANOVA within males, trend for main effect of Genotype, F(1, 38)=2.628, p=0.1; 2-way ANOVA within females, main effect of ELA, F(1, 36)=9.734, p=0.003; **Fig. 6I**). Finally, we measured the count of fecal boli and find that, under ELA conditions, mCRHR1-KO increases the count of fecal boli in males but decreases it in females (3-way ANOVA, Genotype x Sex x ELA, F(1, 72)=11.05, p=0.001; two-way ANOVA within males, Genotype x ELA interaction, F(1, 36)=5.311, p=0.03, post hoc test, ELA mCRHR1-WT vs. mCRHR1-KO, p=0.1, mCRHR1-KO CTL vs. ELA, p=0.03; two-way ANOVA within females, Genotype x ELA interaction, F(1, 36)=5.946, p=0.02, post hoc test, ELA mCRHR1-WT vs. mCRHR1-KO, p=0.04, mCRHR1-KO CTL vs. ELA, p=0.005; **Fig. 6J**). Collectively, these findings suggest that microglial CRHR1 deletion has lasting, sex-dependent consequences for behavioral responses to threat. In females, mCRHR1 deletion appears to reduce threat reactivity, whereas in males, ELA predominantly influences behavioral responses to threat, particularly increasing freezing. Importantly, mCRHR1 deletion increases the latency to react to the threat in both sexes, suggesting that it may also reduce threat responsiveness in males, depending on the specific measure.

**Figure 6.**
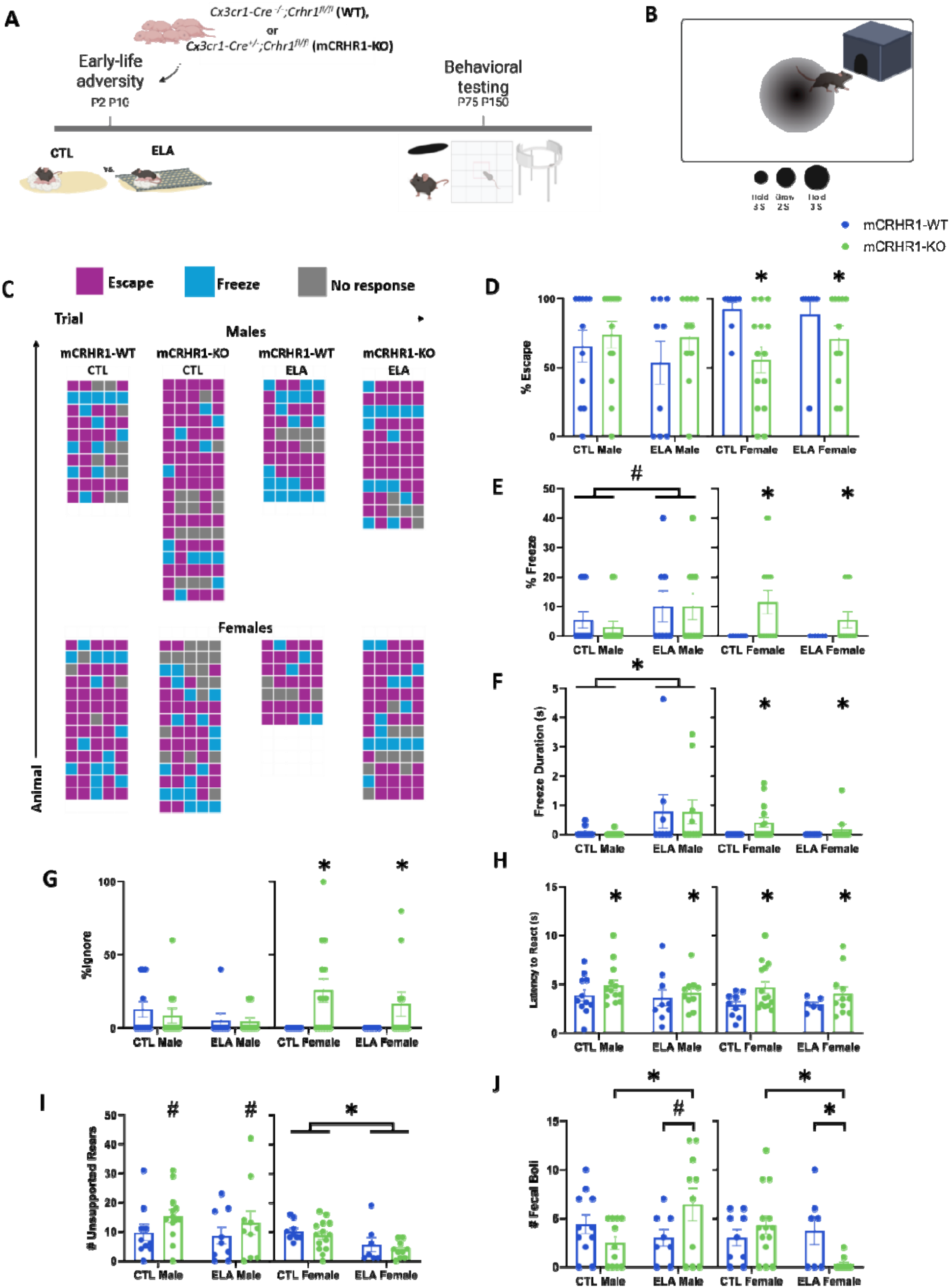
Sex-dependent effects of ELA and mCRHR1 deletion on threat-response behavior. (A) Visualization of the timing of behavioral assays. (B) Schematic of the looming-shadow threat (LST) task. The shadow appears for 3 seconds, grows for 2, and stays for the remaining 3 seconds. (C) Color-coded schematic of the type of response to the stimulus for each animal in each of 5 trials. Purple represents escape, blue represents freeze, and grey represents no response. (D) Percent escape out of 5 stimulus trials. mCRHR1-KO decreases percent escape in females. (E) Percent freeze out of 5 stimulus trials. ELA tends to increase percent freeze in males, whereas mCRHR1-KO significantly increases percent freeze in females. (F) Time spent in the freeze state on average. ELA increases freeze duration in males, whereas mCRHR1-KO increases freeze duration in females. (G) Percent ignore out of 5 stimulus trials. mCRHR1-KO increases percent ignore in females. (H) Average latency to react to the stimulus. mCRHR1-KO increases latency to react to the looming shadow stimulus in both males and females. (I) Number of unsupported rears during the 15-min. habituation period at the start of the test. mCRHR1-KO tends to increase the number of rears in males, whereas ELA decreases number of rears in females. (J) Number of fecal boli. Following ELA, mCRHR1-KO increases the count of fecal boli in males but decreases it in females. n= 9-19 per group. Data are means ± SEMs; *p<0.05, #p<0.1.

### Deletion of mCRHR1 renders females slightly less exploratory and more anxious

To further characterize differences in adult behavior, we conducted the open field test (OFT) and elevated-zero maze (EZM) (**Fig. 7A**). OFT is a widely used behavioral paradigm that assesses locomotion and anxiety-like behavior (Kraeuter et al., 2019). We observe sex differences in locomotor behavior, with females traveling more in total (3-way ANOVA, main effect of Sex, F(1, 75)=7.954, p=0.006; **Fig. 7B**), but traveling less in the center (3-way ANOVA, main effect of Sex, F(1, 75)=5.067, p=0.03; **Fig. 7C**), compared to males. Additionally, mCRHR1-KO showed a trend toward sex-dependent alterations in center exploration, with a tendency for increased distance traveled in males and decreased distance traveled in females (3-way ANOVA, trend for main effect of Genotype, F(1, 75)=2.540, p=0.1; **Fig. 7C**). This genotype-dependent effect follows into less percent time spent in the center, but only in females (3-way ANOVA trend for a Genotype x Sex interaction, F(1, 74)=3.597, p=0.06; 2-way ANOVA within females, main effect of Genotype, F(1, 38)=7.181, p=0.01; **Fig. 7D**). Finally, we measured unsupported rearing as another parameter of exploratory behavior. We find that, in males, mCRHR1-KO increases the count of unsupported rears in CTL conditions, but this is prevented following ELA (3-way ANOVA, trend for Genotype x Sex x ELA interaction, F(1, 74)=3.013, p=0.09; 2-way ANOVA within males, trend for Genotype x ELA interaction, F(1, 36)=4.067, p=0.05; post hoc test, mCRHR1-KO CTL vs. ELA p=0.04, CTL mCRHR1-WT vs. mCRHR1-KO, p=0.1; **Fig. 7E**). In females, we observe a genotype-dependent effect, where mCRHR1-KO decreases the number of unsupported rears (2-way ANOVA within females, main effect of Genotype, F(1, 38)=6.668, p=0.01; **Fig. 7E**), again suggesting increased anxiety-like behavior in females.

**Figure 7.**
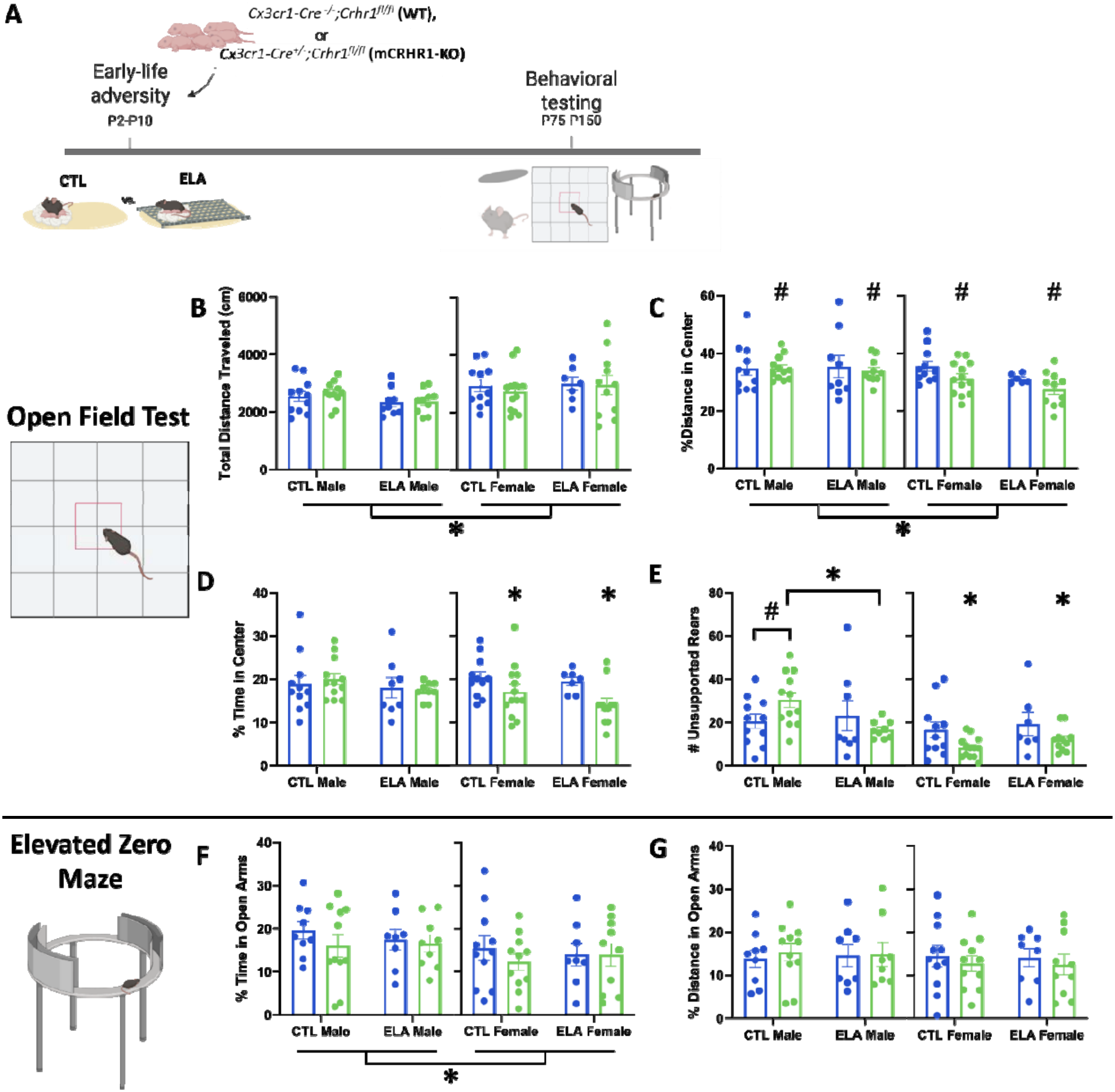
Sex-dependent effects of mCRHR1 deletion and ELA on locomotor activity and anxiety-like behavior. (B) Total distance traveled in the open field test (OFT). Females travel more distance than males. (C) Percent distance spent in the center of the open field. mCRHR1-KO increases percent distance traveled in the center in males but decreases it in females. Females have overall lower percent distance traveled in the center compared to males. (D) Percent time spent in the center of the open field. mCRHR1-KO decreases percent time spent in the center in females. (E) Number of unsupported rears in the open field. mCRHR1-KO male mice have more unsupported rears in CTL conditions, but return to baseline following ELA. mCRHR1-KO decreases the number of unsupported rears in females independent of condition. (F) Percent time spent in the open arms in the elevated-zero maze (EZM) behavioral assay. Female mice generally spend less time in open arms compared to male mice. (G) Percent distance traveled in the open arms of the zero maze. n= 8-13 per group. Data are means ± SEMs; *p<0.05, #p<0.1.

However, no ELA- or mCRHR1-dependent effects appear in EZM-related parameters (**Fig. 7F-G**). A sex effect is observed when measuring the percent time spent in open arms, with females spending less time in the open arms compared to males (3-way ANOVA, main effect of Sex F(1, 69)=3.995, p=0.04; **Fig. 7F**). Altogether, our findings suggest more pronounced effects of mCRHR1 deletion in females, characterized by subtle reductions in exploratory behavior and increases in anxiety-like behavior, at least in the OFT.

## Discussion

This study aimed to investigate CRHR1 signaling in microglia as a potential mediator of the ELA-induced microglial dysfunction that has been described by previous work from our lab (Bolton et al., 2022; Garvin et al., 2026). This dysfunction spans a reduced ability of microglia to prune synapses onto PVN-CRH^+^ neurons, resulting in a hyperactive PVN that alters adult stress responses and leads to aberrant behavior. Importantly, these findings suggest a potential bidirectional relationship between microglia and CRH^+^ neurons in the PVN, raising the question of how CRH signaling itself may directly influence microglial function. CRH has been shown to act locally within the PVN and form an intra-PVN regulatory circuit, likely important for establishing the negative feedback loop (Jiang et al., 2018). Microglia express CRHR1, through which they can directly respond to CRH (Stevens et al., 2003; Wang et al., 2002). However, there is limited literature on the functional significance of CRHR1 signaling in microglia. Previous studies implicate CRHR1 signaling in promoting microglial proliferation and proinflammatory responses, including TNF-α release, and in exacerbating glial inflammation and ischemic injury (de la Tremblaye et al., 2017; Stevens et al., 2003; Wang et al., 2002). However, the extent to which mCRHR1 signaling contributes to microglial functional and morphological adaptations in vivo, particularly following ELA, remains unknown. Here, we investigate whether CRHR1 signaling in microglia mediates the effects of ELA on PVN microglial phenotype and function using a CX3CR1-driven conditional knockout model.

We validated our knockout model by showing that CRHR1-KO decreases expression of the **Crhr1** gene in microglia. However, the observed decrease did not indicate complete gene deletion as we had expected. One possible explanation for the incomplete recombination is the genomic size of the *Crhr1* gene, which spans approximately 45.06 kb in C57BL/6J mice (“MGV,” n.d.), the strain used in this study. Previous studies have demonstrated that Cre-mediated recombination efficiency decreases with increasing distance between loxP sites, with complete recombination often failing when the distance between sites reaches or exceeds 15 kb (Erhardt et al., 2025; Faust et al., 2023). Given that the *Crhr1* allele requires recombination across an approximately 45-kb region, the large distance between loxP sites may have limited Cre-mediated excision efficiency, resulting in incomplete deletion of *Crhr1* in microglia. Nonetheless, we validated a significant reduction in microglial expression of *Crhr1*, and identified significant changes in microglia, synapses, and behavior because of it.

One of the primary findings of this study is that mCRHR1 deletion prevents the ELA-induced increase in excitatory synapse number in the mpdPVN. Consistent with previous findings from our laboratory (Bolton et al., 2022), ELA increased the number of colocalized vGlut2^+^ and PSD95^+^ puncta in mCRHR1-WT animals. Interestingly, this effect was observed in both males and females, whereas previous work identified this effect primarily in males. In our data here, it still appears that males have a stronger effect than females, but it’s not different enough to warrant a sex-specific effect. The difference from our previous work may be due to differences in the background substrain used to generate the CRHR1-fl/fl mouse line (i.e., 129S2/SvPas) vs. the CRH-Cre mouse line we used previously (i.e., C57BL/6N), which have been previously shown to present distinct phenotypes in other contexts (March et al., 2014; Rodgers et al., 2002). Nevertheless, the prevention of the ELA-induced synaptic increase with mCRHR1 deletion suggests that microglial CRHR1 signaling is necessary for the effects of ELA on excitatory synapse number. Importantly, these findings were accompanied by a prevention of the ELA-induced decrease in microglial phagocytic capacity in mCRHR1-KO animals. Together, these observations raise the possibility that mCRHR1 signaling contributes to the ELA-induced synapse excess in the PVN, in part, through alterations in microglial phagocytic function.

Given the changes we observed in microglial phagocytic capacity, we were interested in investigating whether they extend to changes in microglial morphology, another dimension of microglial state. Our results suggest that mCRHR1 signaling is important in regulating morphological state, particularly following ELA. We initially detected lower per-cell microglial volume in mCRHR1-KO following ELA, which we found was driven primarily by a reduction in microglial process volume rather than soma volume. Consistent with this finding, Sholl intersection analysis revealed reduced branching complexity in ELA-exposed mCRHR1-KO microglia, likely contributing to the observed decrease in process volume. When measuring the average number of branching points, another extension of Sholl analysis, we observed that ELA and mCRHR1-KO both reduced the number of overall branching points. A comparable pattern of additive effects of ELA and genotype was observed for convex hull volume, a measure of microglial territorial coverage. Given that the ELA-exposed mCRHR1-KO group exhibited alterations in both phagocytic capacity and morphology, we next investigated whether these measures were associated. Indeed, we observed a negative correlation between microglial phagocytic capacity and Sholl intersections, indicating that greater phagocytic capacity was associated with lower morphological complexity. This observation is consistent with the traditionally described association between increased phagocytic activity and a more amoeboid or “activated” microglial morphology (Cao et al., 2025; Giulian, 1987; Neumann et al., 2008). However, emerging literature cautions against assuming a direct relationship between microglial morphology and function, as these features do not necessarily change in parallel in all contexts (Henze et al., 2026; Paolicelli et al., 2022). Together, these findings indicate that both ELA and mCRHR1 deletion contribute to morphological variation in microglia, which is associated with changes in microglial phagocytic capacity.

Beyond microglial and synaptic changes, we identified alterations in 3V size following mCRHR1 deletion and ELA. Deletion of mCRHR1 decreased 3V area under ELA conditions in both males and females. ELA- and genotype-dependent effects were also present in pup weight and estimated brain area; however, the reduction in 3V size persisted following normalization with these variables, prompting us to investigate potential microglial mechanisms underlying this phenotype. We identified that ELA increased P2RY12^+^ microglial volume in the 3V lining—a finding that, to our knowledge, has not been previously reported. Importantly, the combination of ELA and mCRHR1 deletion increased microglial phagocytic capacity along the 3V lining, whereas in the PVN, the ELA-induced decrease in microglial phagocytic capacity was prevented in mCRHR1-KO mice, suggesting region-specific changes in phagocytic capacity. Although we did not directly assess microglial engulfment of specific 3V-associated cellular compartments, the increased phagocytic capacity observed alongside reduced 3V size in ELA-exposed mCRHR1-KO animals raises the possibility that increased microglial engulfment of ventricular-associated material may contribute to this phenotype. Notably, reductions in 3V size were observed in both the lumen and cellular lining. The cellular lining contains tanycytes and ependymal cells, which contribute to the transport of CRH, as well as other hormones and neuropeptides, into the CSF (Du et al., 2023; Langlet et al., 2013). Thus, increased microglial engulfment of ventricular-associated cellular material could potentially contribute to reductions in both the cellular lining and lumen. Together, these findings raise the possibility that microglial CRHR1 signaling contributes to the developmental regulation of structures surrounding the ventricular system, although the cellular and molecular mechanisms underlying these changes remain to be determined.

Interestingly, the effects of ELA and mCRHR1 deletion on body weight were largely restricted to early development. Although ELA-associated reductions in body weight persisted at P21, these differences were no longer evident by P60. Similarly, the genotype-dependent effects observed during early postnatal development did not persist into adulthood. These findings suggest that the influence of mCRHR1 signaling on body weight may be particularly relevant during early developmental periods. However, given that our CX3CR1-based conditional knockout model also targets peripheral macrophages, we cannot exclude the possibility that peripheral CRHR1 deletion contributed to the observed genotype-dependent effects on body weight. The adult body composition measurements revealed additional sex-dependent effects of ELA. In particular, ELA was associated with changes in the relative proportions of fat and lean mass, with opposite patterns observed between males and females, and a further effect of mCRHR1-KO in females only. This suggests that normalization of body weight in adulthood does not necessarily indicate that all of the physiological consequences of ELA and mCRHR1 deletion have resolved. Developmental changes in the programming of body composition may persist into adulthood even when differences in overall body weight are no longer detectable. Future studies could explore the effects of a metabolic challenge introduced later in life to determine whether CRHR1 signaling influences the brain’s response to subsequent metabolic stress.

Finally, we investigated whether developmental alterations associated with mCRHR1 deletion were accompanied by changes in threat-response behavior, exploratory behavior, and anxiety-like behavior. Interestingly, the behavioral consequences of mCRHR1 deletion were more pronounced in females. In the LST task, mCRHR1 deletion decreased escape responses while increasing freezing and non-responses in females, and also increasing response latency in both sexes, suggesting decreased threat reactivity. These findings suggest that mCRHR1 signaling may enhance active behavioral responses to threatening stimuli (i.e., escape behavior), while diminishing freezing and non-responses to a simulated predator threat. Interestingly, in the OFT, mCRHR1 deletion decreased the percentage of time spent in the center in females, potentially indicating increased anxiety-like behavior. However, neither ELA nor mCRHR1 deletion significantly altered the measured parameters in the elevated-zero maze. The variability in behavioral outcomes across assays may reflect the distinct behavioral and environmental contexts probed by each test. OFT and EZM, for example, can produce divergent measures of anxiety-like behavior, potentially due to differences in novelty and exploratory demands (Garvin et al., 2026).

Additionally, the effects of ELA in the present study were relatively limited and varied across behavioral measures. This may reflect the sensitivity of individual assays to detect additional effects of ELA. For example, escape responses to the looming-shadow stimulus were highly prevalent across animals, potentially producing a ceiling effect that limited the ability to detect further increases in escape behavior following ELA. In contrast, mCRHR1 deletion produced several behavioral alterations that were sex- and assay-dependent. These findings suggest that mCRHR1 signaling contributes to sex-dependent differences in threat-response and anxiety-like behavior, with females exhibiting more pronounced behavioral alterations following receptor deletion.

Previous studies investigating global CRHR1 deletion have reported reduced anxiety-like behavior and impaired stress responses, suggesting that CRHR1 signaling contributes to the regulation of stress-related behavior (Smith et al., 1998; Timpl et al., 1998). However, studies targeting CRHR1 in specific neuronal populations demonstrate that its behavioral effects are circuit-dependent, with deletion from forebrain glutamatergic neurons reducing anxiety-like behavior, whereas deletion from midbrain dopaminergic neurons produces the opposite effect (Refojo et al., 2011). Together, these studies suggest that the behavioral consequences of CRHR1 deletion depend on the cellular populations in which signaling is disrupted. Our findings extend this work by implicating mCRHR1 signaling in the regulation of threat-related behavior, with behavioral effects that vary by sex and context.

Several limitations should be considered when interpreting these findings. First, although we identified parallel changes in microglial phagocytic capacity, we have not yet directly established whether altered microglial synapse engulfment accounts for the observed differences in excitatory synapse number, rather than potential changes in synaptogenesis. Future studies examining earlier developmental timepoints may help determine whether alterations in synaptic engulfment precede changes in synapse number. Finally, the context- and sex-dependent behavioral outcomes indicate that additional studies are needed to determine how early developmental alterations associated with mCRHR1 deletion contribute to later behavioral phenotypes, which may be affected by changes in other brain regions besides the PVN in our brain-wide microglial deletion model.

In conclusion, our findings identify microglial CRHR1 signaling as an important contributor to the effects of ELA on early postnatal brain development. Deletion of mCRHR1 prevented the ELA-induced excitatory synapse excess in the PVN and the ELA-induced decrease in microglial lysosomal capacity, while simultaneously producing a smaller and less complex microglial morphology. mCRHR1 deletion also altered third ventricular development, resulting in reduced ventricular size. These developmental changes were accompanied by sex- and context-dependent differences in adult behavior, with females exhibiting more pronounced deletion-associated alterations in anxiety-like behavior and threat responses, whereas males showed greater sensitivity to ELA-induced increases in freezing behavior. Importantly, the findings suggest that mCRHR1 signaling does not regulate the effects of ELA in a uniformly protective or detrimental manner. Whereas mCRHR1 deletion protected against the ELA-induced excitatory synapse excess and lower microglial lysosomal capacity within the PVN, it was also associated with potentially adverse alterations in ventricular development and adult behavior, highlighting the potential consequences of disrupting this signaling pathway across multiple developmental processes.

## Acknowledgments

The authors would like to thank the Division of Animal Resources at Georgia State University for providing exceptional care to our animals. The authors would also like to acknowledge the Imaging Core Facility at Georgia State University for their excellent support and assistance in this work. Lastly, we would like to acknowledge Simran Naik, Michelle Sequeira, and Logan Ouellette for their outstanding technical support in this research.

This work was supported by NIMH K99/R00 Pathway to Independence Award #MH120327, Whitehall Foundation Grant #2022-08-051, and NARSAD Young Investigator Grant #31308 from the Brain & Behavior Research Foundation and The John and Polly Sparks Foundation.

## Notes

### Competing Interest Statement

The authors have declared no competing interest.

